# Ranking topology-aware DNA probes using the stability of uninterrupted matched segments

**DOI:** 10.64898/2026.12.17.774944

**Authors:** Thijs Van der Snickt, Maja Krajinovic, Pieter Mestdagh, Ivan Brukner

## Abstract

Whether a probe’s matched bases form one long paired region or split into short fragments was associated with the selectivity under one fixed hybridization condition, beyond global duplex stability. Nearest-neighbor (NN) thermodynamics, melting temperature and mismatch count are essential for DNA probe design, but they compress an alignment into global scalar descriptors. Under fixed stringency, off-targets with similar numbers of mismatches can retain one long paired region or fragment the same matches into short boxes, with different residual hybridization. We introduce *Z*box,NN, a topology-aware retained-box score that applies established NN energetics locally to contiguous paired boxes and reports selectivity as a discrimination free energy in kcal/mol. *Z*box,NN contributes one NN-weighted term per retained island, which separates it from the Effective Complementary Island score (*S*ECI), a sum of squared retained-core lengths, and from the sub-box count Nbox(L,k): with equal weights it counts retained islands rather than sub-boxes, and it is often dominated by its most stable island unless others have comparable weights. Reanalysis of published same-burden microarray datasets supports retained continuity as a determinant of signal. Across two tiling panels of 17-mer allele-specific probes against *KRAS* c.34 G>T and *BRAF* c.1799 T>A (1,211 probes, 16 stringency conditions), *Z*box,NN added increasing predictive information beyond the scalar duplex free energy as stringency rose and improved recovery of the measured top 5% of probes over topology-only scoring and folding software. In 600 probes spanning 10 additional oncogene targets, *Z*box,NN outperformed *S*ECI in 8 of 10. The resulting design rule is to preserve intended continuity, fragment the strongest off-target retained box, and validate candidates in the final assay format.

## INTRODUCTION

Probe design traditionally relies on GC content, melting temperature (Tm), mismatch count, and full-duplex NN free energy (Δ*G*_NN_). These quantities provide indispensable information, yet they lack topological context when one probe must discriminate closely related amplicons under one fixed hybridization condition. Two off-target alignments can contain the exact same number of mismatches but vastly different alignment topology, defined as the linear arrangement of matches, mismatches, and exposed edges along the probe-target duplex. One sequence may preserve a long, uninterrupted paired region that stabilizes the off-target signal, while another splits those same matched bases into short, unstable fragments. Whole-duplex and retained-segment descriptors summarize different aspects of an alignment and may therefore provide complementary ranking information; the two configurations above retain the same matches in different arrangements, and their hybridization behavior differs substantially [1].

This challenge is particularly acute in room-temperature and point-of-care (POC) nucleic acid diagnostics. In formats such as post-PCR lateral-flow assays, abundant amplicon yield combines with isothermal operation, offering minimal opportunity for thermal tuning or stringent post-hybridization washes. Under these fixed-stringency conditions, even weak off-target cross-reactivity can produce false-positive signal. The same constraint appears across formats: ambient-temperature HPV genotyping resolves high-risk types on one shared buffer, lateral-flow assays set specificity through probe-target stability in a single buffer, and allele-specific capture panels resolve one mismatch at a fixed wash stringency across hundreds of probes [2–4]. An effective probe must therefore balance raw binding affinity with structural discrimination, preserving intended base pairing while actively fragmenting continuous paired regions in closely related non-target sequences [5].

The diagnostic basis for resolving closely related sequences under shared reaction conditions was demonstrated in earlier empirical probe-selection and ambient-temperature HPV typing studies. Specifically, it was established that high-risk HPV genotypes could be distinguished under shared, non-denaturing, PCR-compatible conditions without individual thermal optimization for each target; what made this possible was not a better melting-temperature match but the choice of probes whose off-target alignments retain only short, fragmented paired regions, which is the observation this work puts on a thermodynamic footing [2]. These results were extended through a systematic in vitro selection scheme for oligonucleotide probes that discriminate between closely related target sequences and a corresponding high-resolution typing protocol [6–7]. The present work does not claim that those early selection schemes used the retained-box framework explicitly; rather, it uses those functional, fixed-stringency HPV panels as an empirical foundation to establish a generalized, topology-aware thermodynamic framework.

The concept of evaluating retained match continuity was earlier formalized through the Effective Complementary Island (*S*ECI) empirical scoring rule [8]. In that framework, formal matched islands (*Li*) are reduced by exposed-edge penalties (*ei*) to yield retained cores (*Li* − *ei*), which are squared and summed (∑(*Li* − *ei*)^2^) to score off-target fragmentation. While *S*ECI proved that mismatch placement, rather than count alone, drives hybridization signal across ambient diagnostic panels and microarray benchmarks, it remained an uncalibrated, temperature-independent empirical scoring rule rather than a thermodynamic model. External microarray studies reinforced the same conclusion from independent angles: tiling arrays showed that staggered mismatches are more disruptive than centered ones at equal count, long-oligo perfect-match/mismatch studies demonstrated that evenly distributed mismatches suppress signal more than randomly placed ones, comparative genomic hybridization (CGH) analyses showed that the length of the longest contiguous paired region explained substantially more variation in signal ratios than mismatch position or identity in that dataset, and zipper/partition-function modeling provided a mechanistic basis for position-dependent mismatch discrimination [9–12].

Two steps separate that empirical rule from the score used here. The first is counting: an island of length L contains Nbox (L,k) = (L − k + 1)(L − k + 2)/2 contiguous sub-boxes of length at least k, so a longer island offers more places at which a duplex can nucleate, and *S*ECI behaves as a convenient quadratic proxy for that count. The two measures are not interchangeable: with k = 3, one retained core of length 4 gives *S*ECI = 16 and Nbox = 3, while two cores of length 3 give *S*ECI = 18 and Nbox = 2, so they can rank the same alignment in opposite order. The second step is weighting. Counting treats every sub-box as equally useful, which cannot hold at a working temperature, where a box of 12 base pairs and a box of 6 differ by orders of magnitude in stability. In contrast, *Z*box,NN assigns one NN-derived weight per retained island; it is a temperature- and sequence-dependent ranking descriptor, not a weighted sub-box count. That thermodynamic reading is a deliberate departure from the study that introduced *S*ECI, which offered the square as a convex ranking device and declined the thermodynamic claim [8]. We make the departure because NN weighting permits explicit temperature- and salt-dependent scoring, while transferability between assay formats remains to be established; what we retain from the original work is that placement matters at fixed mismatch number.

The central distinction in this design lens is therefore not topology versus thermodynamics; it is thermodynamics without spatial structure versus thermodynamics with spatial structure (**Fig. 1**). Classical scalar thermodynamics aggregates an aligned duplex into a single summary parameter (Δ*G*_NN_), effectively projecting positional information onto a single spatial coordinate (**Fig. 1A**). A topology-aware approach preserves the linear arrangement of retained pairing by applying NN logic directly to each continuous paired box (b) and integrating them into a retained-box scoring formulation (*Z*box,NN) across variable assay stringencies (**Fig. 1B**).

**Fig 1:**
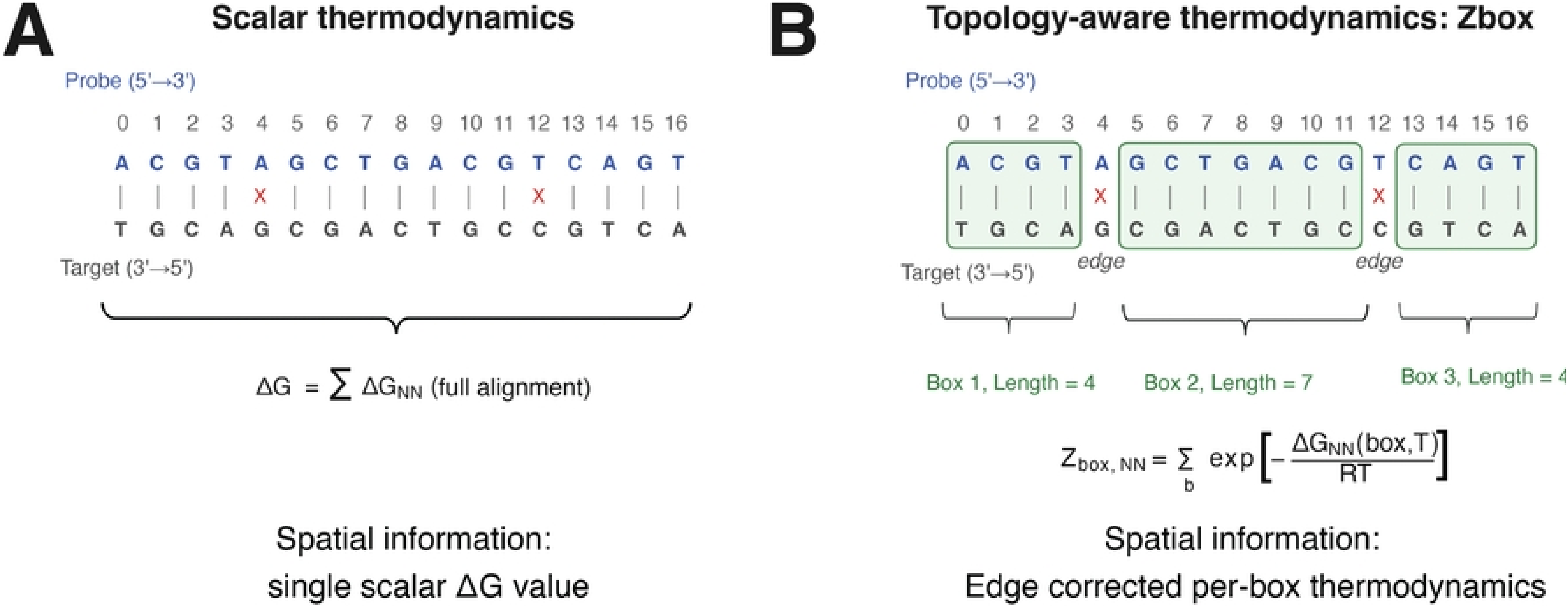
Two descriptor families for the same probe-target alignment. (**A**) Whole-duplex descriptor: scalar models sum NN interactions across the full alignment into a single global ΔG value; position along the duplex is not retained. (**B**) Retained-segment descriptor: Zbox,NN partitions the alignment into discrete retained continuous paired segments, each contributing one NN weight computed from that segment’s sequence at the assay temperature, with edge corrections deciding which segments are retained.

Here, we formalize this distinction, derive the combinatorial and thermodynamic basis for the retained-box score (*Z*box,NN), and benchmark it against both its topology-only predecessor (*S*ECI) and the full-duplex nearest-neighbor (NN) free energy (Δ*G*_NN_) across 1,211 allele-specific 17-mer probes targeting *KRAS* c.34 G>T and *BRAF* c.1799 T>A mutations over a 16-condition stringency sweep [13]. We show that *Z*box,NN is an NN-weighted sum with one term per retained island: under unit weighting it reduces to the number of retained islands, not to *N*box. *N*box counts the contiguous sub-boxes inside an island and is the quantity the quadratic form of *S*ECI approximates; the three are related but distinct. Its added predictive contribution is stringency-dependent and yields up to a 2.7-fold improvement over *S*ECI in top-quantile probe identification. Across 10 additional oncogene targets from the same study it leads *S*ECI in 8 of 10 target sets, a descriptive tally rather than an independent validation. By unifying spatial alignment topology with NN energetics, this framework delivers an auditable, format-flexible design rule for engineering high-specificity probes in point-of-care and lateral-flow diagnostics.

## MATERIALS AND METHODS

### Theoretical formulations & retained-box thermodynamics

A formal matched island is an uninterrupted run of Watson-Crick matches in a probe-target alignment (*Li*). A retained core (*bi*) is calculated by subtracting mismatch- or gap-exposed edges (*ei* ∈ {0,1,2}) from the formal island length:

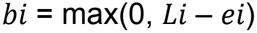

Only retained cores meeting *bi* ≥ *k* are preserved for scoring (where *k* is the minimum sub-box length threshold; default *k* = 2).

The empirical Effective Complementary Island score is defined as [8]:

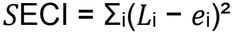

The quadratic term acts as a convex ranking rule that penalizes fragmented alignments relative to single long retained islands of equal match count. The combinatorial basis for this rule is given by:

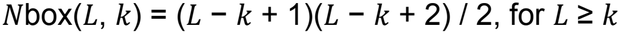

which counts the number of contiguous sub-boxes of length ≥ *k* within an island of length *L*. Because *N*box grows quadratically with *L*, *S*ECI serves as a quadratic empirical proxy for the number of nucleation-competent sub-boxes.

The thermodynamic extension, *Z*box,NN (*k*, *T*), integrates spatial box distribution with NN stability:

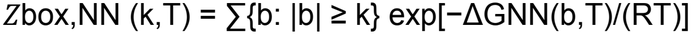

where the sum runs over the retained islands of the alignment, one term per island, and ΔG_NN_(b,T) is the NN free energy of island b at temperature T. The edge correction ci = Li − ei decides which islands are retained (ci ≥ k); the energy itself uses the full island. Three conventions fix how the number is read. ΔG_NN_ is a free energy of hybridization, so the most stable retained island carries the largest weight. The sum has no reference state, so only the ratio between two alignments is meaningful; selectivity is therefore reported as ΔGdisc = −RT ln[*Z*box,NN(MT)/*Z*box,NN(WT)] in kcal/mol, where MT and WT denote the mutant-allele and wild-type targets, which is the log ratio used in the correlations times a constant. The unit follows from the construction and places the score on a free-energy scale; it is not a measured binding free energy and is not claimed to be one. The sum is a ranking descriptor over the islands of one alignment, not a partition function over complete duplex configurations: each retained island contributes one weight calculated from that island’s NN free energy, and no physical state in which the other islands stay paired is implied. With equal weights the sum would count retained islands; Nbox and *S*ECI count sub-boxes within an island, so they are related measures rather than limiting cases. A worked example: the fragmented design of **Fig. 2D** (matched runs of 4, 3, 4, 3, 4 and 2 nt) keeps three islands at k = 2 (edge-corrected cores 3, 2 and 2), so the sum has three terms, each computed from the full sequence of its island, while the same alignment contains eleven sub-boxes of length ≥ 3. The deposited code implements exactly this definition.

**Fig 2:**
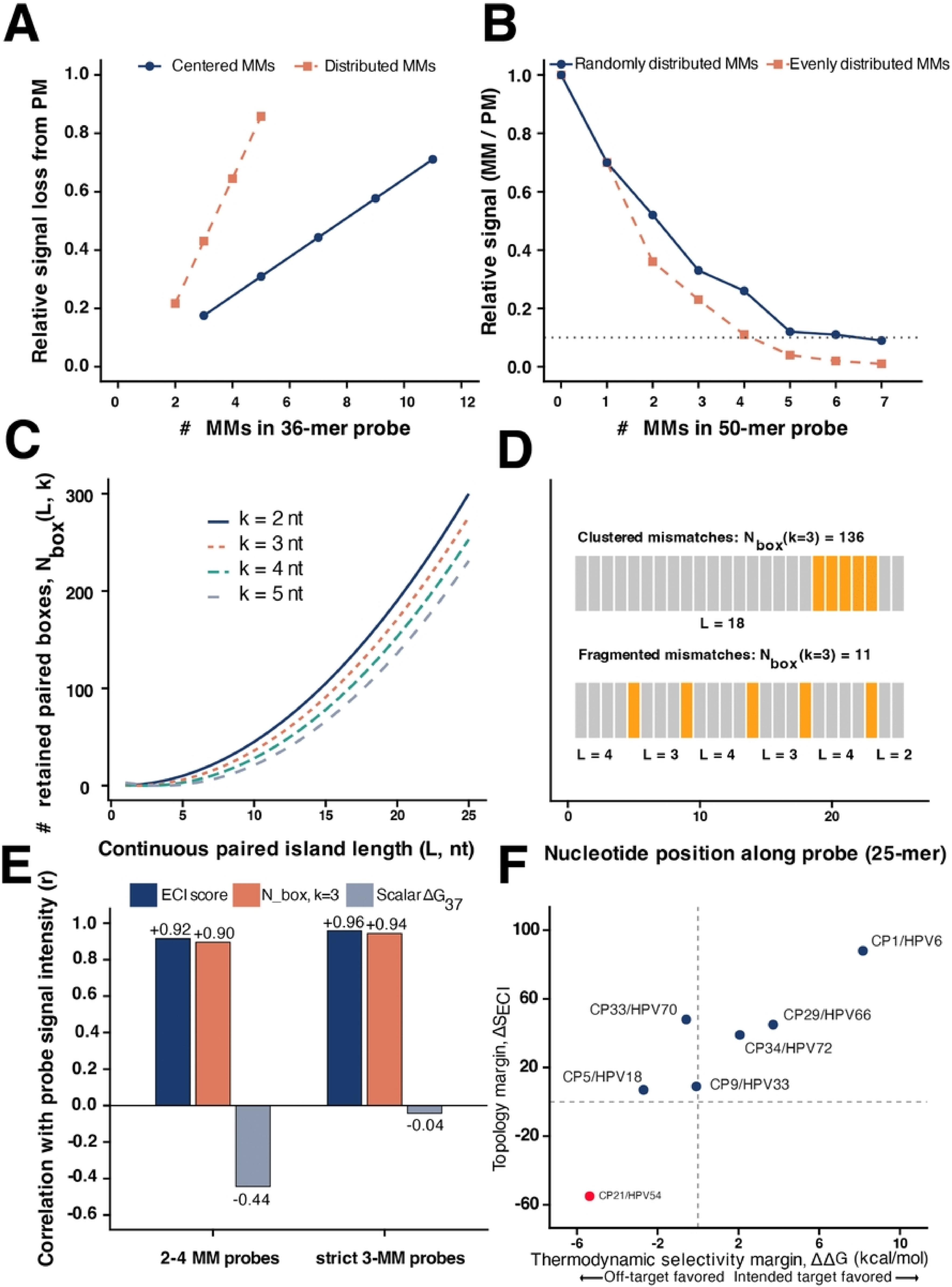
Empirical mismatch topology evidence, biophysical box combinatorics, and diagnostic benchmark audits. (**A**) Relative signal loss in 36-mer probes comparing centered mismatches (∼7% loss/MM) against distributed mismatches (∼21% loss/MM). (**B**) Relative signal in 50-mer probes showing greater signal suppression for evenly distributed versus randomly distributed mismatches (11% vs 26% retained signal at 4 MMs). (**C**) Quadratic growth of the nucleation sub-box pool (Nbox) versus continuous paired island length (L) across stringency thresholds (k = 2-5 nt). (**D**) Design schematic comparing a clustered 5-mismatch probe (18-nt island; Nbox = 136) to a fragmented 5-mismatch probe (4+3+4+3+4+2 nt blocks; Nbox = 11). (**E**) Benchmark correlation (r) of SECI, Nbox (k = 3) and scalar ΔG37 with intensity across 2-4 MM (n = 8) and strict 3-MM (n = 5) probe subsets.(**F**) Fixed-stringency audit of an ambient 39-probe HPV panel plotting thermodynamic margin.

### Thermodynamic parameterization & NN computations

The standard-state NN free energy ΔG_NN_(b,T) for each retained island b was computed using the unified NN parameters of SantaLucia 2004, including helix-initiation terms for terminal base pairs at both ends of each island [14]. The sensitivity of the primary results to this once-per-island convention is quantified in **S1 Table**. Temperature dependence was modeled using the standard thermodynamic relation:

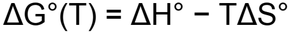

The enthalpy (ΔH°) and entropy (ΔS°) values were taken from the tabulated dinucleotide-step parameters. Salt corrections for monovalent (Na+) and divalent (Mg2+) cations followed established models. All three model classes are evaluated at the hybridization temperature of the assay being modelled, not at a fixed 37 °C, so that no model is favoured by a temperature mismatch. The relation ΔG°(T) = ΔH° − TΔS° assumes a vanishing heat-capacity change; this is the standard assumption behind the unified parameters and is retained here, but it limits extrapolation far from the temperatures at which those parameters were determined. Enthalpies and entropies are the unified NN values of SantaLucia and Hicks (2004); the monovalent salt term is the entropic form ΔS_salt = 0.368 (N − 1) ln[Na+] of the same unified treatment, applied per retained island [14]. At the 1 M Na+ of the primary benchmarks this term is zero; it is evaluated at the stated salt of every other condition, including the 600 mM arm of the stringency sweep. No divalent correction is applied. The code that computes every score, including the folding-software comparator, is provided with the manuscript (see Data and code availability). Because the weights depend exponentially on the NN parameters, |dZ/Z| = |d(ΔG)|/RT, the sensitivity of every ranking to the parameter set is assessed by resampling the stacking parameters within their reported uncertainty; recomputation of the rankings with the single-molecule unzipping parameter sets of Huguet et al. and Rissone et al., is a natural further test of parameter dependence and is not included here [15–16].

### Datasets and evidence layers

The manuscript separates evidence roles (**S2 Table**); score definitions are collected in **S3 Table**. Same-burden external microarray studies provide the strongest tests of topology because the number of mismatches or gross duplex stability is held approximately constant while placement varies. The benchmarking data use purpose-designed allele-specific probe panels measured under controlled stringency. A generalization panel of 10 additional oncogene targets tests whether the framework extends beyond the primary benchmark.

### Same-burden physical controls

The Seringhaus/Gerstein 36-mer tiling array study provides centered versus staggered mismatch comparisons [9]. The Deng/Zhou 50-mer perfect-match/mismatch (PM/MM) study provides even versus random mismatch distribution and temperature-dependent stringency thresholds [10] (**S4** and **S5 Tables**). The Rennie/Hoyle 60-mer CGH study provides maximum perfect-match length analysis [11]. The Naiser zipper/partition-function model provides mechanistic context [12]. An Affymetrix fixed-mismatch subset provides a small clean control at fixed mismatch count [17–18]. An ambient-temperature HPV probe panel provides diagnostic application context [2].

### Retrospective benchmark

The Van der Snickt allele-specific hybridization panels provide per-probe selectivity for two clinically relevant single-nucleotide variants measured at a fixed stringency, *KRAS* c.34 G>T (68 °C, 1000 mM NaCl) and *BRAF* c.1799 T>A (60 °C, 1000 mM NaCl) [13]. They are used here as a published measurement series, on the same footing as the array datasets above, and were not generated for this analysis. Selectivity was measured as the ratio of mutant-allele (MT) normalised counts to wild-type (WT) normalised counts, where 100/0 and 0/100 denote hybridization mixtures containing only the MT or only the WT synthetic target at equal total concentration; perfectly matched (PM) and mismatched (MM) probes are abbreviated accordingly throughout. A 16-condition stringency sweep was performed: *KRAS* at 58-68 °C (6 temperatures × 2 salt concentrations: 600 and 1000 mM NaCl) and *BRAF* at 52-64 °C (4 temperatures × 1000 mM NaCl) [13].

### Generalization panel

Ten additional oncogene targets (*EGFR* c.2369 C>T, *EGFR* c.2573 T>G, *FGFR3* c.746 C>G, *HRAS* c.37 G>C, *KIT* c.2447 A>T, *KRAS* c.183 A>C, *MTOR* c.6644 C>A, *PIK3CA* c.1633 G>A, *PIK3CA* c.3140 A>G, *RET* c.2753 T>C) were measured with 70 probes each (5 MT PM + 5 WT PM + 60 probes with intentional terminal mismatches at positions 1, 2, 16, 17 across 5 window positions) [13]. The model comparison uses the 60 intentional-mismatch probes of each target, 600 in total; the perfect-match probes set the reference and are not ranked.

### Model classes compared

The model classes compared are: (i) *S*ECI, the topology-only effective complementary island score; (ii) *Z*box,NN(k,T), the retained-box score, which adds NN weights to the same topology; and (iii) the free energy of the probe-target duplex as folding software computes it, with the dedicated internal-loop, bulge, terminal-mismatch and dangling-end parameters of the DNA parameter set. Class (iii) was computed with ViennaRNA 2.8 under its DNA parameters, run as a user would run it, with the program free to find the most stable alignment of probe and target [19]. To check that one calculation can stand for the class, the same 1,211 probes were also scored with RNAstructure DuplexFold, with UNAFold hybrid-min as distributed in OligoArrayAux, the mfold lineage behind most commercial oligo analysers, and with the thermodynamic alignment of primer3, and a melting-temperature calculation with the NN internal-mismatch tables was added as the quantity a routine oligo-analysis tool reports (**S6 Table**) [20–23]. **Figs 3** and **5** show all of these scores except the melting temperature, which is reported in **S6 Table**. One limitation of this comparison is that *Z*box,NN evaluates the designed alignment, whereas folding software is free to realign, so the contrast combines an alignment effect with a scoring effect. The deposit contains the same-alignment check: evaluating the designed register with ViennaRNA’s DNA loop tables predicts the measured selectivity no better than R² = 0.06 (**S6 Table**, **part D**: the same calculation with the alignment fixed to the designed register), so at identical alignment the retained-box weighting, not the alignment choice, carries the difference. The per-probe table released with the allele-specific panels also carries a scalar column labelled Δ*G*_NN_. The published scalar NN model, with its edge and mismatch-interaction corrections enabled, reproduces this column exactly on both panels (Spearman 1.00; **S6 Table**, **part C**), so the column is the published model’s own prediction rather than an independent measurement. **Figs. 3** and **5** report it as the published empirically corrected NN model, not as an independent tool. The stringency sweep of **Fig. 4** uses that column as its reference, because it is the only descriptor available at every condition.

**Fig. 3:**
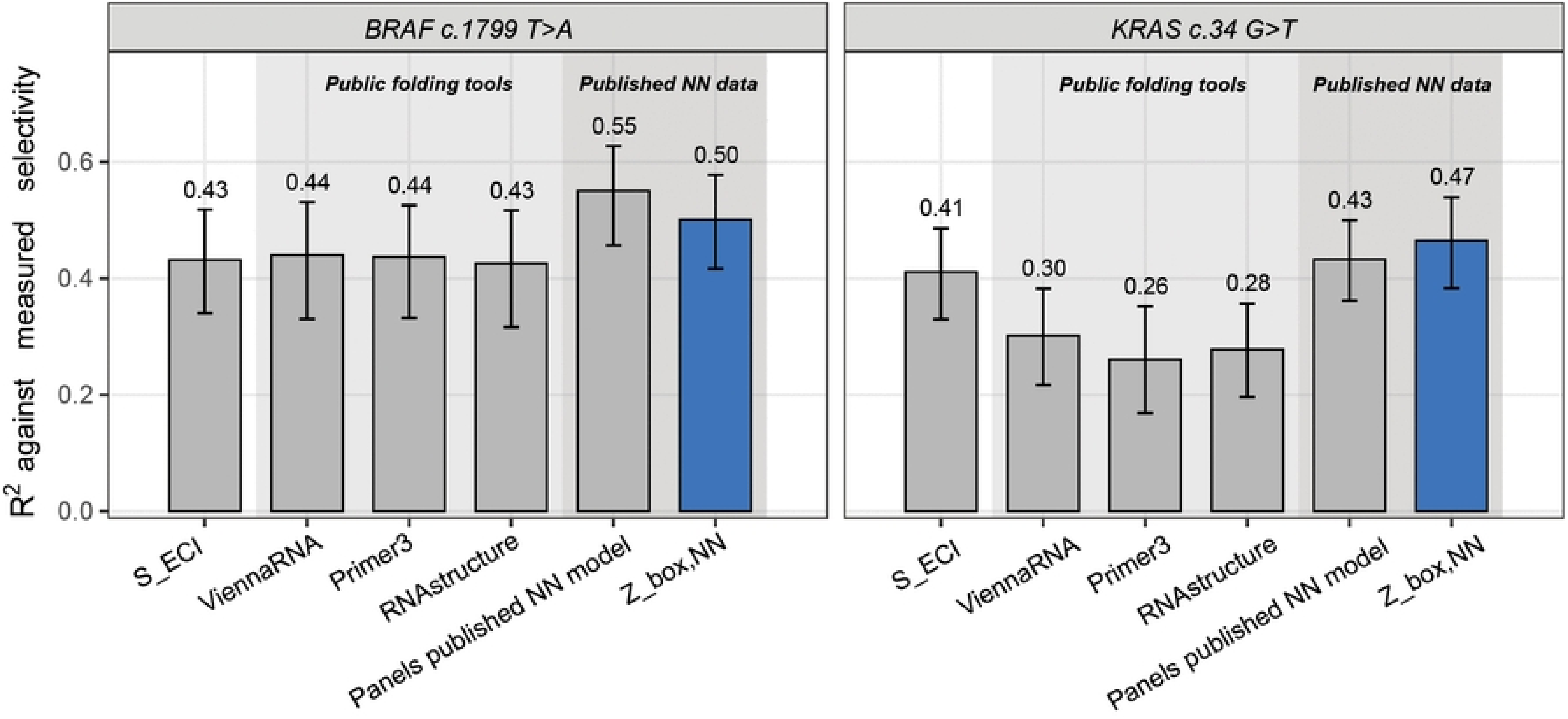
Variance of measured allele selectivity explained by each scoring approach. R² against measured log₁₀ selectivity for the BRAF panel at 60 °C (n = 606 probes) and the KRAS panel at 68 °C (n = 605), both at 1 M Na+, for six approaches in two tiers: the topology baseline without thermodynamics (SECI); the publicly available tools, free to find their own alignment (ViennaRNA, primer3, RNAstructure); and the NN-data scores evaluated in the designed register, the published scalar NN model distributed with the panel, an empirically corrected NN calculation, and Zbox,NN, the same NN energies applied locally to the retained boxes (highlighted). Bars show 95% bootstrap confidence intervals. **S6** and **S15 Tables** report the underlying values and statistical comparisons.

**Fig. 4:**
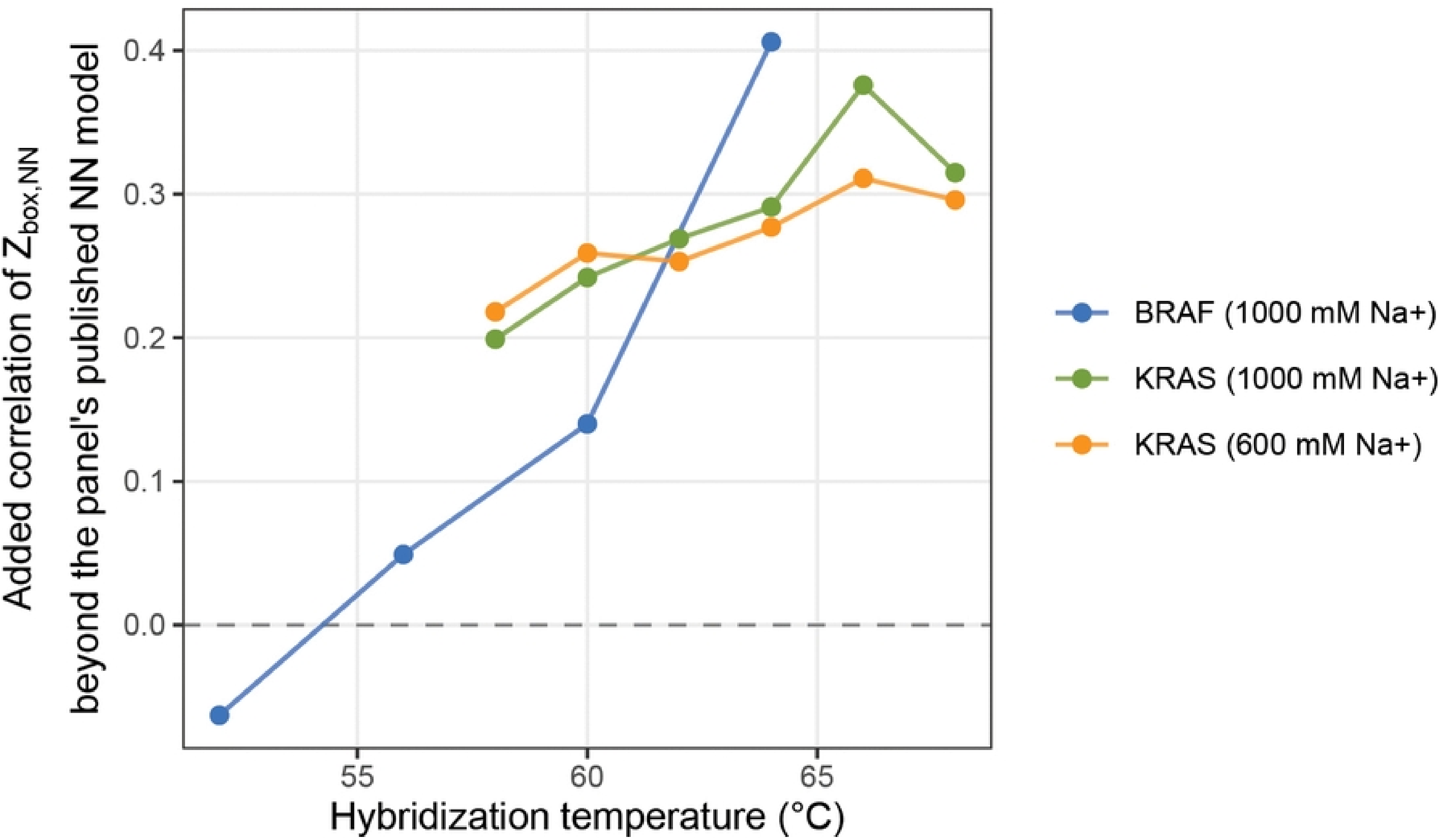
Topology contributes more as stringency rises. Added correlation of Zbox,NN with measured log10 allele selectivity, beyond the scalar free-energy column distributed with the panel, against hybridization temperature for the three salt and target conditions of the 16-condition sweep (KRAS 58-68 °C at 600 and 1000 mM NaCl, BRAF 52-64 °C at 1000 mM NaCl). The dotted line marks zero added correlation. That column is the published NN model of this panel [13] and the only descriptor available at every condition, which is why it serves as the reference here; Fig. 3 compares all the tools, including the folding programs, at the primary conditions.

**Fig 5:**
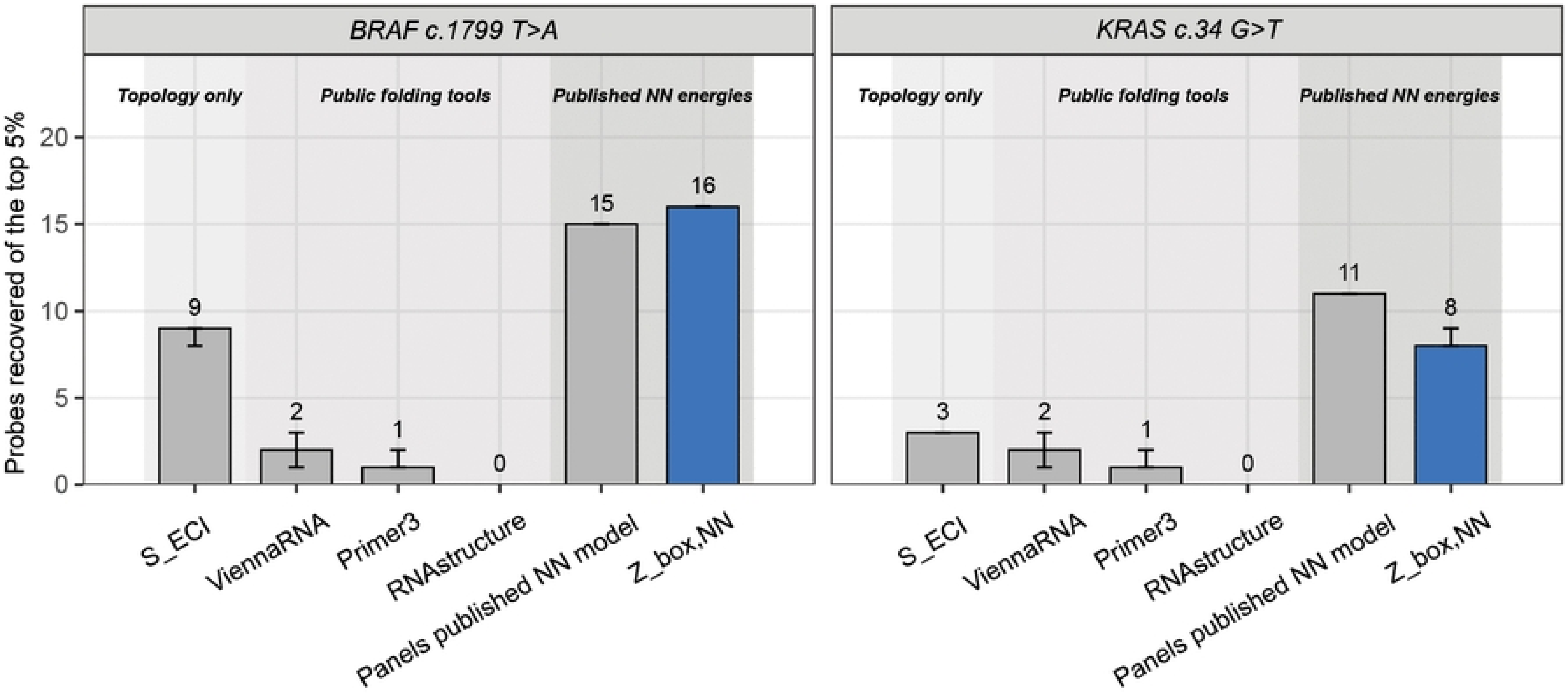
Best probes recovered by each scoring approach. Of the 31 probes with the highest measured selectivity in each panel (top 5%), the number that each of the six approaches of Fig. 3 also places in its own top 5%. Folding free energies are strongly tied, so bars are medians over 1,000 random tie-breaks; whiskers show the 25th-75th percentile of the same tie-break distribution (**S17 Table**, **part B**).

### Statistical analyses and model comparisons

Where row-level data were available, correlations were computed between signal endpoints and retained-continuity descriptors such as *bi*, *S*ECI and Nbox. Where only published aggregate values were available, the values were reconstructed from reported equations or figures and labelled as literature-reported aggregates (**S4**, **S5** and **S7-S13** Tables). Correlations were computed between log10-transformed selectivity predictions and log10-transformed measured selectivity ratios, and Pearson r and R² are reported. Partial correlations were computed by regressing out the effect of one model from both the other model and the measured selectivity, then correlating the residuals. Top-quantile identification rates were computed as the fraction of the measured top-performing probes recovered within the top x% ranked by each model. Differences in explained variance between models scored on the same probes are reported with 95% bootstrap confidence intervals, since the raw differences are small relative to their sampling uncertainty. Differences between top-quantile identification rates are tested with McNemar’s exact test on the paired outcomes of the two scores over the same measured top probes, repeated over 1,000 random tie-breaks with the median p value reported. In plain terms, McNemar’s test is a paired comparison: it looks only at the probes where the two scores disagree and asks whether one score wins those disagreements more often than the other. Uncertainty arising from the thermodynamic parameters themselves is propagated separately by resampling the stacking parameters, since the Boltzmann weights depend on them exponentially.

### Probe-design algorithm for fixed-stringency assays

1. **Define Targets:** Specify intended amplicon sequences and assemble a NN off-target panel.
2. **Candidate Generation:** Generate exact-complement, shifted, shortened, and limited intentional-mismatch probe variants.
3. **Conventional Filtering:** Filter candidates using standard scalar rules: GC content, melting temperature (Tm), full-duplex ΔG_NN_, self-structure (hairpin/dimerization), and synthesis constraints.
4. **Topology Audit:** Align candidates against intended and non-intended target windows to compute retained islands, *S*ECI, and where possible *Z*box,NN.
5. **Risk Ranking:** Rank off-target alignments by retained-box risk Nbox/Zbox,NN rather than raw mismatch count alone. The highest-weight island is a rapid first-pass flag, while full *Z*box,NN accounts for multiple similarly stable islands.
6. **Local Redesign Move:** Modify probe boundaries or introduce targeted mismatches to split the highest-risk off-target retained box while preserving intended on-target continuity.
7. **Empirical Validation:** Validate final lead candidates under full assay conditions (buffer composition, temperature, surface chemistry, flow rate, and readout threshold).

## RESULTS

### Spatial topology adds discriminatory information beyond number of mismatches

To determine whether hybridization loss is governed by absolute mismatch count or spatial mismatch architecture, we analyzed probe performance across independent, same-burden datasets where mismatch number was held constant while spatial placement varied. Scalar descriptors are not blind to mismatch context: the NN tables assign different penalties to different mismatch identities and neighbours. What they lack is a term for where the remaining matches sit, so two alignments carrying the same mismatches in different places receive similar predictions, as the published datasets reanalysed in **Fig. 1A-B**. However, cross-platform re-analysis reveals that spatial distribution, specifically the fragmentation of continuous base-paired regions, is a major determinant of hybridization efficiency under same-burden conditions (**Fig. 1A-B**; [9–12]).

Direct comparison of sequences with identical mismatch counts demonstrate the magnitude of this spatial topology effect. In 36-mer probes, distributed mismatches were approximately 3-fold more disruptive than centered mismatches at identical mismatch counts: fitted linear regressions reveal a ∼7% signal loss per centered mismatch versus ∼21% loss per distributed mismatch (**Fig. 2A**) (**S7 Table**) [9]. A 50-mer study confirms that this spatial penalty generalizes across array platforms, with evenly distributed mismatches suppressing signal compared to randomly placed consecutive mismatches [10]. At a burden of 4 mismatches, evenly spaced probes retained only 11% of perfect-match signal compared to 26% for randomly placed probes, a 2.4-fold ratio (**Fig. 2B**). Together, these same-count controls associate spatial fragmentation of retained base pairing, rather than mismatch count alone, with a major share of the signal loss.

Beyond overall mismatch distribution, this spatial penalty is strongly associated with the length of the longest contiguous paired region (*L*max), which explained more variation than mismatch position or identity in this dataset. Re-analysis of an independent 60-mer CGH dataset demonstrates that *L*max alone accounts for 43% of the variance in signal ratios between 1-mismatch and 2-mismatch probes (r = 0.65; **S8 Table**) [11]. By contrast, conventional sequence factors such as specific mismatch position (4.6% of variance) and base substitution type (0.95% of variance) explained substantially less variance.

This empirical dominance of *L*max is consistent with a nucleation-limited zipper mechanism, in which surface duplex formation requires initial pairing within an unbroken island before propagating outward [12,24–25]. Nucleation is a kinetic concept, so we treat it here as a mechanistic interpretation of the observation and not as part of the scoring model, which is evaluated at equilibrium.

### From empirical topology (***S***ECI) to topology-aware thermodynamics (***Z***box,NN)

While same-burden empirical data establish that spatial architecture dictates duplex stability, formalizing this principle requires quantifying how retained pairing scales mathematically. The empirical retained-island score (*S*ECI) offers an intuitive visual metric, but its square term is grounded directly in box combinatorics. A continuous, uninterrupted paired island of length *L* contains:

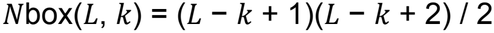

contiguous sub-boxes of length ≥ *k*, each representing a distinct potential nucleation site (**Fig. 2C**). Curves generated across varying stringency thresholds (*k* = 2,3,4,5nt) demonstrate that *N*box grows quadratically once island length exceeds *k* (**Fig. 2C**). Thus, the square-like scaling of *S*ECI approximates the quadratic growth in the number of nucleation-competent sub-boxes.

This quadratic dependence offers a physical rationale for probe specificity at identical mismatch counts (**Fig. 2D**):

• **Clustered mismatches**: A 25-mer probe carrying 5 grouped mismatches leaves an initial unbroken 18-nt paired island and a terminal 2-nt match. For k = 3, the 18-nt island contains Nbox (18,3) = 16 × 17/2 = 136 sub-boxes, creating substantial off-target retained-box capacity (**Fig. 2D**).

• **Fragmented mismatches**: The same 5 mismatches can be distributed to divide the probe into short blocks. At k = 3, the blocks contribute 3 + 1 + 3 + 1 + 3 + 0 = 11 sub-boxes (or 3 under a stricter keff ≥ 4 filter). Fragmentation therefore reduces the predicted off-target retained-box pool at the same number of mismatches (**Fig. 2D**).

The NN-weighted retained-box score, *Z*box,NN, complements sub-box counting by assigning one NN-derived weight per retained island:

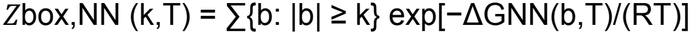

This retains standard NN physics while mapping where stabilizing enthalpy sits along the duplex. In doing so, *Z*box,NN connects partial-denaturation zipper models with surface thermodynamics. Global scalar free energy tracks solution thermodynamics well across unconstrained probe sets (*r* = 0.85; **S9 Table**) but weighting the retained islands separately captures the position-dependent nucleation thresholds that scalar averages miss [12,26]. Furthermore, the minimum retained-box length that best tracks the signal (*k*eff) shifts with stringency: temperature sweeps are consistent with higher assay temperatures being better described by longer contiguous paired boxes (*k*eff ≈ 5 at 50 °C) and low-stringency conditions by shorter fragments (*k*eff ≈ 2) (**S10 Table**) [10]; this is an effective threshold read from published data, not an independently calibrated physical constant, and the sweeps constrain the temperature dependence of the score weights, not measured temperature-dependent fragmentation of the duplex. This weighting has a direct consequence for the two designs just described. Each additional base pair multiplies the weight of a box by exp(|ΔGbp|/RT), which for the average unified NN step is about 2.9 at 68 °C and 3.9 at 60 °C, so the clustered design above, which retains an 18-nt island, is not merely counted more often than the fragmented design, it is weighted more heavily by orders of magnitude [14]. For an alignment retaining boxes of 12 and 6 bp the longer box carries more than 99% of *Z*box,NN at every condition used here, but two or more similarly stable islands can contribute cumulatively. With two or three equally weighted islands, *Z*box,NN is respectively two or three times the single-island contribution; this does not imply proportional measured hybridization. Thus, the strongest-island criterion is an approximation when other island weights are comparable; Nbox and *S*ECI count sub-boxes within an island and are related topology-only measures, not limiting cases of it. Quantifying what the summation adds: restricting the sum to its single largest term, the weight of the most stable island alone, gives R² = 0.46 on *KRAS* and 0.49 on *BRAF*, against 0.47 and 0.50 for the complete sum (per-probe values in the deposited master score table), so the summation adds a small complementary term on top of the dominant-island criterion. Published data point the same way: in the 60-mer CGH series reanalysed in **Fig. 2D**, the longest retained match alone accounts for 43% of the variance in signal ratios [11].

### Benchmark analysis and diagnostic audits

With the combinatorial foundations of *S*ECI and *Z*box,NN established, we evaluated whether topology-aware scoring captures signal variation missed by scalar thermodynamics. We benchmarked *S*ECI and *Z*box,NN against standard full-duplex free energy (Δ*G*_NN_) across controlled microarray data.

Rather than relying solely on large, heterogeneous probe sets, we first implemented a compact stress test on Affymetrix control probes carrying two to four mismatches (*n* = 8), with a strict three-mismatch subset (*n* = 5) as the fixed-count control [17–18]. The primary strength of this controlled subset is that holding number of mismatches constant removes a major thermodynamic confound, isolating the specific effect of spatial arrangement. In this stress test, *S*ECI and Nbox (*k* = 3) correlated strongly with measured signal intensity (*r* = +0.92 and *r* = +0.90, respectively). Scalar Δ*G*_NN_ correlated with intensity at *r* = −0.44, the sign expected when a more negative free energy accompanies stronger binding, so it tracked overall duplex stability rather than where the mismatches sat (**S11** and **S12 Tables**) [17–18].

As a focused mechanistic illustration, we examined a strict 3-mismatch subset (n = 5). With mismatch load fixed, scalar ΔG_NN_ provided little discrimination (r = −0.04), **Fig. 2E**, whereas *S*ECI (r = +0.96) and *N*box at k = 3 (r = +0.94) were positively correlated with the remaining intensity variation (**Fig. 2E**, **S12 Table**). Given the small sample, this subset is an illustrative same-burden control rather than a standalone statistical validation.

As an applied diagnostic anchor, a fixed-stringency audit of an ambient-temperature 39-probe HPV typing panel indicates that scalar thermodynamics (ΔΔG) and spatial topology (Δ*S*ECI) can nominate different cross-hybridization risks (**Fig. 2F**, **S13 Table**) [2]. For boundary pairs such as CP33/HPV70, a negative thermodynamic margin flags potential scalar risk, while a positive topology margin is consistent with off-target pairing being fragmented into short, retained blocks. The magnitude of this margin depends on sequence scope: the ECI report, which scored the full capture-probe and HPV motif sequences, gives +0.51 kcal/mol for the same pair [8], while the fixed probe/window scope used here gives −0.58 kcal/mol; both agree that the CP33/HPV70 margin is weak (|ΔΔG37| ≤ 0.6 kcal/mol).

Conversely, CP21/HPV54 falls in the lower-left quadrant (ΔΔG < 0, Δ*S*ECI < 0), where both criteria agree on a long, unfragmented off-target retained region; the original panel audit records this pair as a conservative risk flag rather than as demonstrated cross-hybridization. Together, these audits illustrate how retained-box topology can add structural discrimination when scalar free-energy summaries are non-identifying.

### Allele-specific benchmark: *Z*box,NN adds NN weighting to retained-box topology

The retained-island score *S*ECI assigns equal weight to every base pair: its square term approximates the quadratic growth of nucleation-competent sub-boxes but ignores sequence-dependent stability. *Z*box,NN provides a complementary descriptor by weighting each retained island with NN energetics, rather than weighting every sub-box. This adds sequence-dependent stability information to the topology-only description. The central question is whether this extension loses the information *S*ECI captured, and whether the added thermodynamic dimension provides value beyond what scalar Δ*G*_NN_, the standard external baseline, already supplies.

To test this, we benchmarked three descriptions of the same probe-target pair, which differ in what they use: topology without thermodynamics (*S*ECI); thermodynamics without topology, the free energy of the full duplex, the loop-aware calculation a designer would obtain from folding software, so the scalar descriptor and the folding-software value are one description; and thermodynamics applied locally to the retained boxes (*Z*box,NN). The comparison therefore spans two tiers: the folding and alignment programs are publicly available tools that a designer can run directly but that are free to realign, while the two NN-data scores evaluate the designed register, whose position-dependent NN parameters are published only in Hadiwikarta et al. and our earlier panel study [13–26]. We benchmarked all three on a panel of 17-mer probes that was designed for a study of mismatch interactions, not selected for this comparison, targeting *KRAS* c.34 G>T and *BRAF* c.1799 T>A [13]. Both panels comprise the full selectivity range from near-perfect discrimination to near-complete cross-reactivity. Selectivity was measured as the ratio of mutant-target to wild-type-target normalized counts at 100/0 and 0/100 concentrations. This panel systematically evaluates how intentional secondary mismatches enhance target discrimination: introducing an additional mismatch creates a 1-mismatch duplex with the mutant target but a 2-mismatch duplex with the wild-type target, driving high selectivity by fragmenting wild-type pairing below the critical nucleation threshold while preserving a stable paired island on the mutant target.

At primary conditions (*KRAS* 68 °C, 1000 mM NaCl; *BRAF* 60 °C, 1000 mM NaCl), *Z*box,NN explained R² = 0.47 of the measured log10 selectivity on *KRAS* and 0.50 on *BRAF*, against 0.41 and 0.43 for the topology-only score and 0.30 and 0.44 for the duplex free energy returned by folding software (**Fig. 3**). Single-model per-probe results for the same conditions are deposited in **S14 Table**.

The NN energies of *Z*box,NN are the same published tabulated stacking parameters that folding software uses; the difference is where they are applied, folding software sums them over the most stable full alignment it can find, whereas *Z*box,NN applies them only to the retained boxes.

Because the probes are a single finite sample of the design space, we resampled them with replacement to see how much the advantage varies: bootstrap resampling puts the advantage over *S*ECI at 0.05 on *KRAS* and 0.07 on *BRAF* (95% CI 0.02 to 0.08 and 0.04 to 0.10), and over the folding value at 0.16 on *KRAS* (0.10 to 0.23) and 0.06 on *BRAF* (−0.003 to 0.137); every interval excludes zero except the last, where the advantage is marginal (**S15 Table**). The result is a property of the approach rather than of one program: primer3 reaches 0.26 on *KRAS* and 0.44 on *BRAF* and RNAstructure 0.28 and 0.43, with RNAstructure tracking ViennaRNA closely where the two can be run at the same temperature (Pearson r = 0.88 on *KRAS* and 0.99 on *BRAF*), and the melting temperature a routine oligo analyser reports is weaker still (**S6 Table**) [20–22].

The descriptions are not redundant, which is the result that matters for design: adding *Z*box,NN to the folding value raises the explained variance from 0.30 to 0.49 on *KRAS* and from 0.44 to 0.57 on *BRAF* (incremental F test on the in-sample fit: F = 218.7, p = 1.9 × 10⁻⁴² on *KRAS* and F = 189.7, p = 1.0 × 10⁻³⁷ on *BRAF*; **S15 Table**). Duplex stability and retained-box topology therefore carry different information, and neither replaces the other. The scalar NN column published with the panel (**S6 Table**, **part C**) performs strongly on its own data, sitting between *S*ECI and *Z*box,NN on *KRAS* and above *Z*box,NN on *BRAF*; it is the panel’s own published model rather than an independent tool, and *Z*box,NN still adds information beyond it (partial correlations of 0.32 on *KRAS* and 0.14 on *BRAF*, **S16 Table**) with comparable recovery of the best probes (**Fig. 5**).

A probe designer evaluating the same candidates with standard folding software obtains the free energy of the probe-target duplex, including loop and terminal-mismatch parameters. On these panels that prediction explains less of the measured selectivity than retained-box scoring, and it often cannot tell probes apart: the single most common predicted value is shared by about three quarters of the probes in a tiling series (77% on *KRAS* and 70% on *BRAF*), because the program finds its best alignment away from the interrogated base and so never pays the mismatch penalty (**S6 Table**). Loop parameters alone therefore do not capture the positional effect that fixed-stringency allele discrimination depends on.

A 16-condition stringency sweep (*KRAS* 58-68 °C × {600, 1000} mM; *BRAF* 52-64 °C × 1000 mM) reveals when the advantage of *Z*box,NN over Δ*G*NN emerges (**Fig. 4**). At low stringency, the partial correlation of *Z*box,NN beyond Δ*G*NN is modest (r ≈ 0.2 for *KRAS* at 58°C; negative for *BRAF* at 52 °C), indicating that uniform box weights add little when the duplex is mostly intact. As temperature rises, the score increasingly favors longer retained boxes over short fragments, and the partial correlation increases across the tested temperature range. The additional predictive contribution of retained-island scoring increased with stringency in these datasets; the underlying physical mechanism remains to be established. The reference in this sweep is the scalar column distributed with the panel, because it is the only descriptor available for every probe at every condition; as **S6 Table** (**part C**) shows, this column is the published scalar NN model’s own output, reproduced numerically to within 10⁻¹⁵ kcal/mol at the primary conditions, not merely matched in rank. The sweep is therefore read as a trend, that topology contributes more as stringency rises, and not as a quantitative comparison with the primary-condition numbers (**S16 Table**) [13].

The partial correlation analysis confirms that the transition from *S*ECI to *Z*box,NN preserves the structural insights of the baseline model while integrating sequence-dependent thermodynamics. In this benchmark, *S*ECI added little residual predictive information once *Z*box,NN was included, with partial correlations of r partial ≈ -0.005 (*KRAS*) and +0.010 (*BRAF*). These results show that *Z*box,NN retains the topological information captured by *S*ECI while adding sequence-dependent NN weighting; mathematically, however, its unit-weight limit is the number of retained islands, which is neither *N*box nor *S*ECI.

Beyond overall R², probe design requires identifying the best candidates. Of the 31 probes with the highest measured selectivity in each panel, *Z*box,NN places 16 (*BRAF*) and 8 (*KRAS*) in its own top 5%, against 9 and 3 for *S*ECI and 2 and 2 for the folding value (**Fig 5**; **S17 Table**). Because every model scores the same 31 probes, the counts are paired, and a simple paired test over them supports the gain over the folding value on *BRAF* (p = 0.001) but not on *KRAS* (p = 0.14); the comparisons against *S*ECI remain short of significance on both panels (p = 0.45 and 0.33). The direction is the same on both panels. Because the counts depend on how ties are broken, we repeated the comparison over 1,000 random tie-breaks (**S17 Table**, **part B**: the tie-break summary): the medians are stable, the *BRAF* advantage over the folding value reaches p < 0.05 in 99% of the draws (*KRAS* 26%), and the comparisons against *S*ECI rarely do (below 1% on both panels). The recovery counts are marginal totals that overlap substantially; the paired test is computed on the probes recovered by one model and not the other (median discordant counts of 8 versus 3 for *S*ECI on *KRAS* and 14 versus 6 on *BRAF*, and 8 versus 1 and 15 versus 1 for the folding comparisons), and each draw’s paired table with its exact p value is deposited (**S17 Table**, **part C**).

To test whether the upgrade generalizes beyond the primary benchmark, we computed *S*ECI and *Z*box,NN for 600 probes (60 per target) targeting 10 additional oncogene variants (*EGFR* c.2369 C>T, *EGFR* c.2573 T>G, *FGFR3* c.746 C>G, *HRAS* c.37 G>C, *KIT* c.2447 A>T, *KRAS* c.183 A>C, *MTOR* c.6644 C>A, *PIK3CA* c.1633 G>A, *PIK3CA* c.3140 A>G, *RET* c.2753 T>C). Despite the constrained terminal-mismatch design, *Z*box,NN outperformed *S*ECI in 8 of 10 targets (**S18 Table**). An overview of the data and calculations is provided in **S19 Table**. This tally is descriptive: the panel was not used to set the score’s single calibrated parameter (k = 2), so it is held out for this comparison, but with 10 targets and no formal test an 8-of-10 outcome is compatible with a moderate advantage and also with chance, and it should be read as support for consistency of direction rather than as an independent demonstration of effect size; the targets are retrospective published data, so the comparison is a consistency check rather than external validation.

### Translating spatial topology into room-temperature probe design and complex amplicon profiling

The objective of post-PCR lateral-flow probe design is not simply maximizing on-target affinity but balancing robust signal detection against cross-reactivity under fixed room-temperature conditions. To address this, we propose a three-stage, topology-aware screening workflow:

1. **Sensitivity gating (scalar thermodynamics, ΔG_NN_**): Apply the full-duplex NN free energy as an initial stability threshold so intended-target binding remains above the assay detection floor.
2. **Specificity gating (retained-box topology, *Z*box,NN)**: Evaluate non-intended alignments to identify retained paired boxes most likely to exceed the stringency-calibrated background threshold.
3. **Targeted destabilization (local sequence editing):** Modify the highest-risk off-target box while preserving intended-target continuity. In placing the interrogation site, keep it away from the probe ends: a mismatch within about three bases of an end costs little once the end frays, and every descriptor loses accuracy there [11–12].

• Window shifting: Re-center the probe sequence relative to the target locus.

• Terminal trimming: Shorten 5′ or 3′ overlap so off-target continuity falls below the effective nucleation threshold.

• Intentional mismatches: Introduce a secondary mismatch within the off-target retained box to fragment continuous pairing [13].

### Generalization to Complex Amplicon Pools

This decision logic extends naturally to multi-target assays, such as broad-range 16S rRNA bacterial identification, where conserved primers amplify heterogeneous amplicon pools and species discrimination depends entirely on probe specificity under a single, shared hybridization condition [27–28]. In these complex contexts, standard scalar calculations or simple mismatch counts can lose discriminatory resolution, especially for NN sequences under shared stringency. The retained-box framework predicts that probes engineered specifically to fragment off-target retained boxes in NN species may improve specificity; prospective testing is required before treating spatial topology as a generalizable design principle for isothermal and array-based diagnostic platforms.

## DISCUSSION

Nucleic acid hybridization is fundamentally a spatially localized process, yet standard design paradigms traditionally evaluate duplex stability as a single global scalar sum [14]. The findings presented here demonstrate that when total number of mismatches is held constant, spatial architecture, specifically the contiguous length and distribution of retained base-paired islands, acts as a major determinant of duplex stability in fixed-burden comparisons. By parameterizing hybridization through sub-box combinatorics (*N*box) and NN-weighted retained-box sums (*Z*box,NN), this work complements standard thermodynamic calculations by asking not only how much global free energy a duplex possesses, but where that stabilizing free energy is spatially deployed.

A central theoretical contribution of this framework is a combinatorial rationale for nonlinear signal loss when paired regions are fragmented, without requiring nonlinear base-pair energetics. Standard NN terms remain additive, but an uninterrupted island of length L contains (L−k+1)(L−k+2)/2 contiguous sub-boxes of length at least k. Splitting the island sharply reduces this pool of potential nucleation states. *S*ECI therefore serves as a parameter-free quadratic proxy for retained-box multiplicity, whereas *Z*box,NN weights the retained islands by their calculated NN free energies [8,13–14,26]. These are distinct descriptors: equal weights *Z*box,NN counts islands, not sub-boxes. One island dominates the sum only if its weight substantially exceeds the contributions of all other retained islands. Both readings are kept here because they answer different questions: the count explains the shape of the signal-loss curve, the weights rank individual probes.

The allele-specific benchmark supports the practical value of NN-weighted retained-box scoring: *Z*box,NN is a distinct NN-weighted descriptor of retained islands. Under equal weights the sum would count retained islands, not sub-boxes, so Nbox and *S*ECI are related measures rather than limiting cases of it; *S*ECI is a related topology-only quadratic proxy. Under high-stringency conditions where duplexes fragment into localized retained boxes, global scalar free energies can be nuanced by local NN-weighted retained-box sums. Far from contradicting standard thermodynamics, *Z*box,NN directly incorporates standard NN free-energy parameters [14]. While *S*ECI treats all contiguous paired islands of length *L* identically based purely on length, *Z*box,NN weights each retained island by its local stacking free energy via a Boltzmann-like weighting factor [8,14]. Consequently, a 10-bp GC-rich island is assigned a higher nucleation weight than a 10-bp AT-rich island of identical length, reflecting the greater thermodynamic stability of GC stacking interactions during initial nucleus formation [14,26].

This integrated perspective yields practical benefits in this benchmark, recovering top-performing probes up to 2.7-fold more often than *S*ECI at the top 5% threshold under the tested primary conditions and outperforming *S*ECI in 8 of 10 independent targets, although the per-target variances explained are modest and in two of the ten neither score explains more than 5% of the variance, so the tally shows consistency of direction rather than a per-target advantage. Because Nbox and *S*ECI count how many sub-boxes an island contains while *Z*box,NN weights the retained islands by their NN-predicted stability, the two carry different information, and using *Z*box,NN brings sequence-dependent thermodynamics into a description that was previously purely geometric. This spatial perspective adds valuable design resolution when evaluating candidate probes with similar predicted global stabilities. Notably, the baseline scalar Δ*G* models evaluated in our benchmarks already incorporated standard thermodynamic refinements, including mismatch penalties and salt corrections [14]. Under fixed mismatch burdens where scalar models reach a natural resolution plateau, incorporating spatial topology (*Z*box,NN) can provide additional predictive separation. These results suggest that rather than adding higher-order, fine-grained corrections to global scalar models, overlaying a spatial topology lens offers a direct path to refining probe selection under fixed stringency [29].

Nucleation sets how fast a duplex forms and dissociates, not how stable it is once formed, so the mechanism and the score must be kept apart. In a fixed-time, wash-based assay the measured signal depends on both: if hybridization and washing reach equilibrium, the NN weighting carries the prediction and the sub-box count is only a useful proxy; if the wash removes duplexes faster than they re-form, the number of nucleation-competent sub-boxes influences the outcome. Recent kinetic studies demonstrate that the stability and number of nucleating interactions determine DNA hybridization kinetics in a sequence-dependent manner, providing a biophysical basis for why the longest contiguous paired region (*L*max) strongly influences signal ratios [24]. Their finding that nucleation is the rate-limiting step mirrors our definition of *N*box, which explicitly counts nucleation-competent sub-boxes. Similarly, observations that DNA hybridization proceeds through zippering with internal displacement confirm the role of contiguous paired regions as fundamental units of nucleation [25]. Previous studies have noted that standard scalar free-energy predictions alone can show scatter when predicting array hybridization across closely related species, reflecting the challenge of resolving near-target discrimination solely from global energetics [30]. Our retained-box score complements scalar models by supplying this missing spatial dimension. While recent innovations, such as thermodynamics-guided design with competitive blockers or simulation-guided “sloppy” probes, optimize probe performance within the scalar paradigm, our framework provides an additional topology-aware ranking lens that operates synergistically alongside them [31–32]. In diagnostic engineering, recent reviews on antibody-free nucleic acid lateral flow assays emphasize that probe-target stability under fixed buffer conditions governs assay specificity [3]. The retained-box framework offers a practical structural metric for these fixed-stringency platforms, providing a systematic method to evaluate off-target cross-reactivity risk by examining how retained pairing is spatially organized across the target sequence.

That comparison also indicates what retained-box scoring adds to current folding software. Packages such as UNAFold, ViennaRNA and RNAstructure already assign dedicated parameters to isolated mismatches, to consecutive mismatches as internal loops, to bulges and to terminal and dangling bases, so part of the positional dependence examined here is in principle available to any user of those tools. This comparison also mixes alignment and scoring effects, because the folding programs realign freely while *Z*box,NN evaluates the designed register. On these panels this information is not expressed in the predicted free energy: the loop-aware prediction explains R² = 0.30 (*KRAS*) and 0.44 (*BRAF*) of the measured selectivity against 0.47 and 0.50 for the retained-box score, and roughly three quarters of the probes receive an identical prediction because the most stable local duplex slides away from the interrogated base. The useful conclusion is not that folding software is inadequate but that it answers a different question, the stability of the best available duplex rather than the discrimination achieved at a fixed register, and that retained-box scoring is best used as an additional ranking filter alongside it. Where the two agree, the contribution of this work is the auditing view, which identifies which retained region drives an off-target risk and therefore where to place a disruptive change; where they differ, the difference locates the regime in which loop parameters calibrated on folding data do not transfer to surface hybridization under fixed stringency.

Several limitations should be acknowledged. First, the external microarray datasets were reanalyzed retrospectively; they provide valuable same-burden controls, but prospective validation on modern platforms is still needed [9–12,17–18]. Second, the 10-target generalization panel used a constrained terminal-mismatch layout (positions 1, 2, 16, 17), so it explores less topological variation than the primary benchmarks with internal mismatches. Third, the design workflow was evaluated computationally only; it still awaits prospective testing on novel clinical diagnostic panels. Fourth, the nucleation cutoff *k* (*k* = 2 optimal across tested conditions) is empirically calibrated; deriving it from nucleation kinetics remains an open problem. Fifth, the retained-box sum omits loop initiation and loop entropy; fragmentation is penalized through the box weights and the *k* threshold, and helix initiation is charged once per box. Sixth, the Boltzmann weights inherit the uncertainty of the NN parameters exponentially: an assumed uncertainty of 0.1 kcal/mol per motif, used here as a sensitivity scale rather than as the published uncertainty of the parameter set, corresponds to roughly a factor of 1.6 to 1.7 in the weight of a dominant box of 10 to 13 steps. Resampling the NN parameters with a standard deviation of 0.1 kcal/mol per step over 200 replicates lowers R² by less than 0.01 on average and leaves the ranking essentially intact, so the conclusions are robust to parameter uncertainty even though individual weights are not.

Importantly, this retained-box score is designed as a design and audit layer rather than a replacement for physical models. It works alongside full thermodynamic calculations, BLAST alignment tools, and secondary structure predictors to provide additional ranking discrimination under fixed-stringency conditions. By enhancing candidate selection at this resolution ceiling, the framework may assist diagnostic assay development. In translational settings, accurately identifying top-tier candidates takes precedence over global ranking of low-affinity sequences. Incorporating *Z*box,NN into automated candidate selection pipelines may reduce unnecessary synthesis and screening iterations. This capability may be especially relevant for fixed-stringency, room-temperature platforms such as post-PCR lateral-flow biosensors and broad-range 16S rRNA bacterial panels, where universal amplification conditions require discrimination among closely related sequences under identical thermal regimes [3,27–28].

## CONCLUSIONS

This work shows that the spatial arrangement of retained base pairs provides information relevant to probe specificity under fixed-stringency conditions. The score assigns one NN-based weight to each retained matched segment. With equal weights, it counts segments rather than the subsegments within them. In these retrospective panels, it provided complementary information about allele selectivity, with performance varying between targets and evaluation metrics. Concretely, *Z*box,NN shows stringency-dependent gains in the primary benchmark and higher predictive performance than *S*ECI in 8 of 10 additional target sets. We propose reporting retained-box topology alongside conventional scalar metrics and evaluating *Z*box,NN as an additional selection criterion when NN parameters are available; prospective validation in new assay panels remains necessary. Whether this score adds information beyond a loop-aware secondary-structure calculation of the same duplex is the question that decides its practical value, and we address it here: on both benchmark panels the loop-aware calculation explains less of the measured selectivity than either the retained-box score or Δ*G*NN, so, on these panels and with the implementations tested here, retained-box scoring added information that the tested loop-aware calculation did not supply.

## Supporting information

The supporting information contains scoring definitions, derivations, evidence-layer notes, numerical tables S1 Table to S19 Table, source-role audit, stringency calibration and data inventory. CSV files for all supporting tables are included with the submission and are also available on the reproducibility repository (https://github.com/OncoRNALab/Topology-aware-thermodynamics-for-DNA-probe-design-).

## Data availability

All scores reported here are computed by a small open-source package, which takes a probe and a set of intended and non-intended target windows and returns the retained islands, *S*ECI, Nbox, *Z*box,NN, the discrimination free energy and the single largest retained box, together with the loop-aware comparator. The package, a command-line entry point and a browser form for single-probe audits, the notebooks that reproduce every figure and table in this manuscript, and the per-sequence energy values underlying the benchmarks are available at https://github.com/OncoRNALab/Topology-aware-thermodynamics-for-DNA-probe-design- under an open licence. The complete analysis code, raw probe-level data and one CSV file per supporting table accompany this submission as a zipped repository.

## Acknowledgments

The authors acknowledge the scientific foundation provided by earlier probe-selection and HPV typing work, and the public PM/MM microarray studies that made independent topology comparisons possible. During preparation of this work, the authors used OpenAI ChatGPT to improve language and readability. The authors reviewed and edited all AI-assisted output and take full responsibility for the scientific content.

## Author contributions

Conceptualization: I.B., M.K., T.V.d.S. and P.M.; Methodology: I.B.; Formal analysis: I.B. and T.V.d.S.; Investigation: I.B. and T.V.d.S.; Data curation: I.B. and T.V.d.S.; Visualization: I.B. and T.V.d.S; Writing - original draft: I.B. and T.V.d.S; Writing - review and editing: I.B., T.V.d.S. and P.M.; Supervision: I.B. and P.M.; Project administration: I.B.

